# CEREBRO: A competency-based framework for designing and evaluating reproducibility training in bioinformatics

**DOI:** 10.64898/2026.12.16.774637

**Authors:** Nilson A. R. Coimbra, Monyque K. P. Silva, Joaquim Martins-Junior, João V. S. Guerra

**Affiliations:** Brazilian Biosciences National Laboratory (LNBio), Brazilian Center for Research in Energy and Materials (CNPEM), Campinas, SP, Brazil; Brazilian Biorenewables National Laboratory (LNBR), Brazilian Center for Research in Energy and Materials (CNPEM), Campinas, SP, Brazil; Graduate Program in Genetics and Molecular Biology, Institute of Biology, University of Campinas, Campinas, SP, Brazil

**Author notes:** (NARC); (JVSG).

## Abstract

Competency frameworks define the skills expected of bioinformatics learners, while training needs assessments reveal where learners fall short of them and need targeted support. Nevertheless, how such evidence shapes teaching decisions and measurable outcomes is rarely documented. We present CEREBRO (Competency-based Education framework for Reproducible Bioinformatics), a framework that treats computational reproducibility as an assessable educational domain, and report its first application in TRAD2026, an institutional course with Git, container, and Nextflow modules. Learning objectives were translated into 17 competencies across four domains. Baseline self-assessments from 39 participants, grouped into three learner profiles, guided the design of teaching materials. Gaps relative to instructor-defined, profile-specific targets were largest for Nextflow (mean 1.86 on a 0–4 scale) and for integrated computational reproducibility (1.77). After training, matched self-assessments increased by a mean of 0.95 points for Git (n = 31), 1.22 for containers (n = 29), and 1.11 for Nextflow (n = 24), and every competency showed a positive mean change. As the design was observational and outcomes were self-reported, these results reflect perceived proficiency rather than demonstrated skill or a causal effect of training. CEREBRO shows how competency evidence can link needs assessment, course design, and evaluation. All course materials are openly available for reuse.

## Introduction

Computational analysis is now routine in the life sciences, and training must address learning objectives, professional roles, and expected autonomy, not only technical content. Competency-based education and training needs assessment provide complementary foundations for this task. The Curriculum Task Force of the International Society for Computational Biology shifted bioinformatics curricula from lists of topics toward expected capabilities [1–3], later work linked competencies to professional roles [4], and recent frameworks showed that expected proficiency depends on context [5, 6]. Whereas competency frameworks define what learners are expected to know and be able to do, training needs assessments identify what a given group already knows and still needs to learn, and can reveal differences that are not apparent from professional roles alone [7].

Alongside these developments, open science has reshaped how training materials are developed, adapted, and shared. The Carpentries [8,9] and the Galaxy Training Network [10] develop open materials collaboratively, FAIR principles have been applied to training materials [11] and to competency frameworks [12], and initiatives such as the Framework for Open and Reproducible Research Training emphasize the capacity to adapt, contribute to, and lead open resources, particularly in resource-constrained settings [13]. Yet the decisions that connect competencies, needs assessments, and content are seldom made explicit, and improving the design and evaluation of training remains a key challenge of bioinformatics education [14, 15].

We approach this gap through *evidence-informed training design*: an explicit, documented link between competency definitions, learner evidence, instructor decisions, training activities, and outcome assessment, in which instructors interpret assessment data alongside learning objectives and their own expertise. Computational reproducibility is a natural test case, because it depends on the combined use of version control, controlled software environments, workflow managers such as Nextflow [16], and documentation. Integrating these practices in training has been proposed as the most effective way to make reproducibility standard practice [17].

Here, we introduce *CEREBRO (Competency-based Education framework for Reproducible Bioinformatics)* and its prospective application in TRAD2026 (Training in Reproducibility for Data Analysis), an institutional course with Git, container, and Nextflow modules. We aimed to (i) operationalize computational reproducibility as a set of assessable competencies; (ii) demonstrate how baseline evidence informed instructional decisions and documented training activities; and (iii) track changes in self-reported competency after training.

## Results

### The CEREBRO framework

CEREBRO links learner evidence, training design, and evaluation through six stages: (i) target audience definition, (ii) competency assessment, (iii) gap identification, (iv) tailoring training, (v) training delivery, and (vi) outcome evaluation (Fig 1). Baseline self-assessments are compared with instructor-defined, profile-specific targets, and this evidence sets the depth, emphasis, and support of each module; matched pre- and post-training assessments are then compared. A feedback pathway closes the cycle; its first use, a proposal for the next edition of TRAD, is described below.

**Fig 1.**
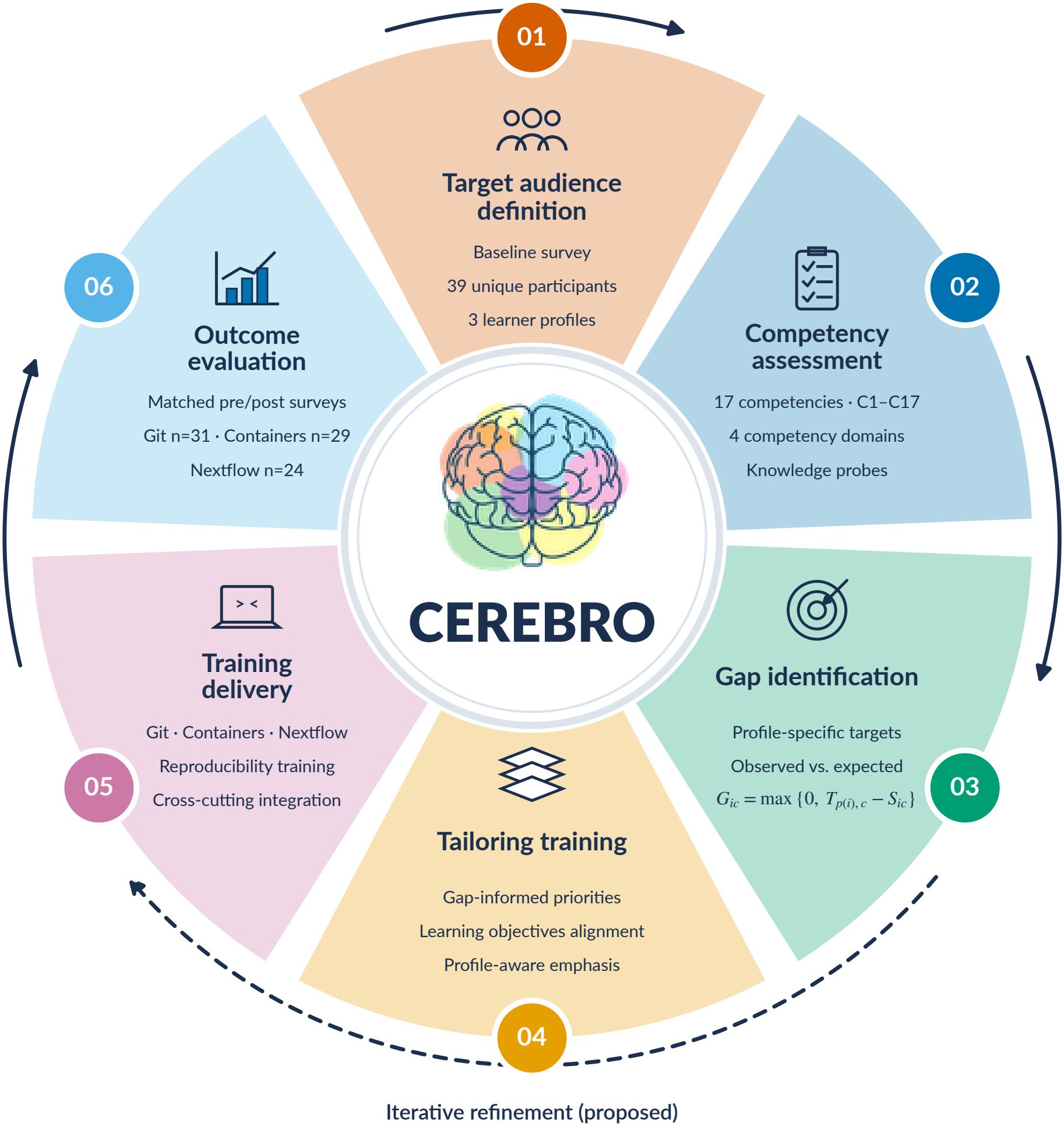
The CEREBRO framework as applied in TRAD2026. Six stages link learner evidence, training design, and evaluation; the dashed feedback pathway has not yet been evaluated.

### Competencies

The TRAD2026 learning objectives were translated into 17 competencies in four domains: Git, containers, Nextflow, and integration (Table 1); Table S1 in S1 Text maps each competency to learning outcomes, activities, and materials. Their wording was identical before and after training.

**Table 1.** Competencies assessed in TRAD2026. Details for each competency are given in Table S1 in S1 Text.

| **Domain** | **ID** | **Competency** |
|---|---|---|
| Git | C1 | Foundations of version control |
|  | C2 | Basic Git operations |
|  | C3 | Collaboration with Git |
|  | C4 | Project organization |
|  | C5 | Application in scientific contexts |
| Containers | C6 | Concept of containerization |
|  | C7 | Container execution |
|  | C8 | Use in HPC environments |
|  | C9 | Building computational environments |
|  | C10 | Integration with workflows |
| Nextflow | C11 | Concept of computational workflows |
|  | C12 | Pipeline execution |
|  | C13 | Pipeline configuration |
|  | C14 | HPC/container integration |
|  | C15 | Troubleshooting |
|  | C16 | Scientific application |
| Integration | C17 | Integrated computational reproducibility |

### Profile-specific targets

Expected proficiency reflects each profile’s responsibilities rather than a single threshold: Wet-lab researchers need to organize files and run established workflows, Bioinformatics participants to develop, adapt, and troubleshoot workflows, and Infrastructure staff additionally to deploy and maintain software. Instructors therefore set a target *T*_*pc*_ ∈ [0, 4] for each profile *p* and competency *c*, shared within a domain (Table 2). Targets are operational parameters, not certification standards or a ranking of profiles.

**Table 2.** Profile-specific competency targets defined for TRAD2026.

| **Learner profile** | **Git** | **Containers** | **Nextflow** | **Integration** |
|---|---|---|---|---|
| Wet-lab | 2.5 | 2.0 | 2.0 | 2.0 |
| Bioinformatics | 3.0 | 3.0 | 3.0 | 3.0 |
| Infrastructure | 3.0 | 3.0 | 3.0 | 3.0 |

### Formative gaps

Let *S*_*ic*_ ∈ {0, 1, 2, 3, 4} denote the baseline self-assessed score of participant *i* for competency *c* (see Materials and methods). For participant *i* with learner profile *p*(*i*), the formative gap was the shortfall from the target:

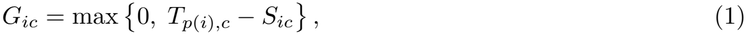

so that *G*_*ic*_ ∈ [0, 4], with zero meaning that the target was met. Gaps were classified as low (*G*_*ic*_ *<* 0.5), moderate (0.5 ≤ *G*_*ic*_ *<* 1.5), or high priority (*G*_*ic*_ ≥ 1.5); these cut-offs are operational. Domain-level gaps averaged the truncated competency gaps, so that scores above target in one competency do not offset shortfalls in another:

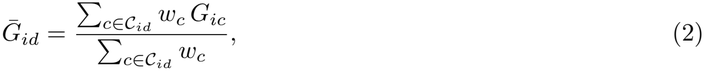

where *C*_*id*_ ⊆ *C*_*d*_ is the set of competencies of domain *d* answered by participant *i* and *w*_*c*_ *>* 0 are weights (here all *w*_*c*_ = 1).

### Cohort and baseline competencies

The baseline survey was completed by 39 participants (19 Wet-lab, 16 Bioinformatics, and 4 Infrastructure; Fig 2). Git scores covered the whole scale, whereas container and Nextflow scores clustered at the low end, particularly for pipeline configuration, troubleshooting, and scientific application, and integrated computational reproducibility (C17) was rated low by most participants (Fig 3).

**Fig 2.**
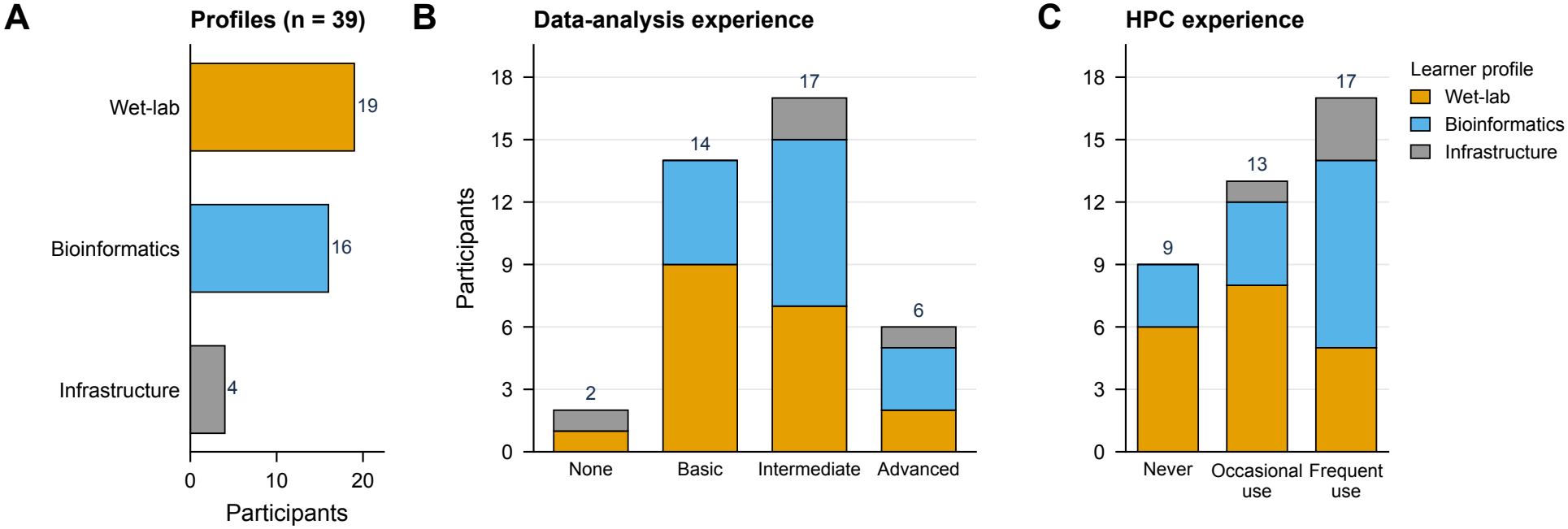
Cohort composition. (A) Participants by learner profile (n = 39). (B) Data-analysis and (C) HPC experience by profile.

**Fig 3.**
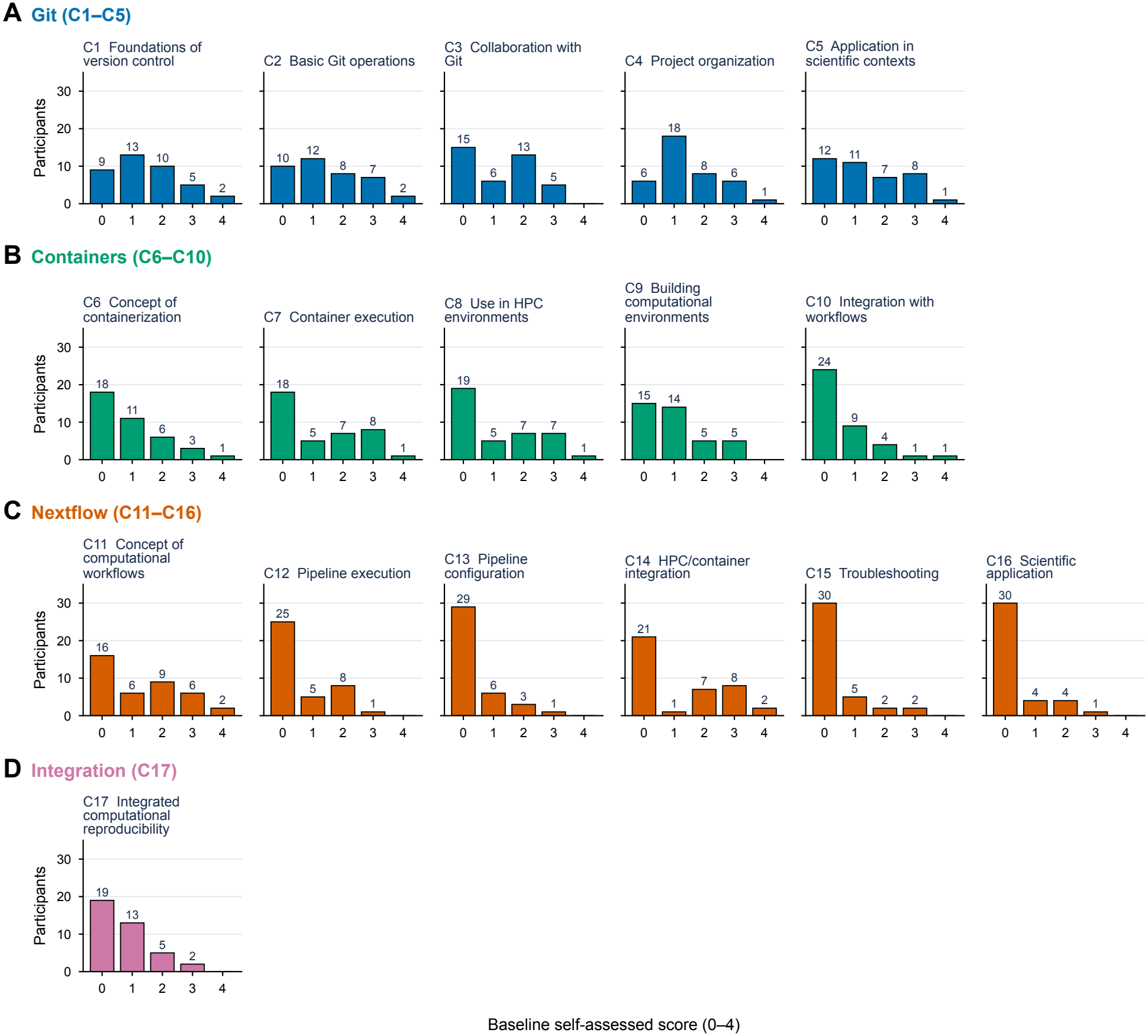
Baseline self-assessed competencies. Distribution of baseline scores (0–4) for (A) Git, (B) containers, (C) Nextflow, and (D) integration (n = 39).

### Formative gaps differ by domain and profile

The largest mean gap was for Nextflow (1.86), followed by integration (1.77), containers (1.59), and Git (1.44) (Fig 4A). Bioinformatics participants had large gaps for Nextflow (2.17), integration (2.12), and containers (1.79), reflecting both their higher targets and low absolute self-ratings (mean baseline 0.83 for Nextflow and 0.88 for integration); Infrastructure participants (n = 4) had their largest gaps for Nextflow (2.58) and integration (2.50); and Wet-lab gaps were similar across domains (1.26–1.46) (Fig 4B). At the competency level (Fig 4C), both computationally oriented profiles had their largest gaps for pipeline configuration (C13), troubleshooting (C15), and scientific application (C16).

**Fig 4.**
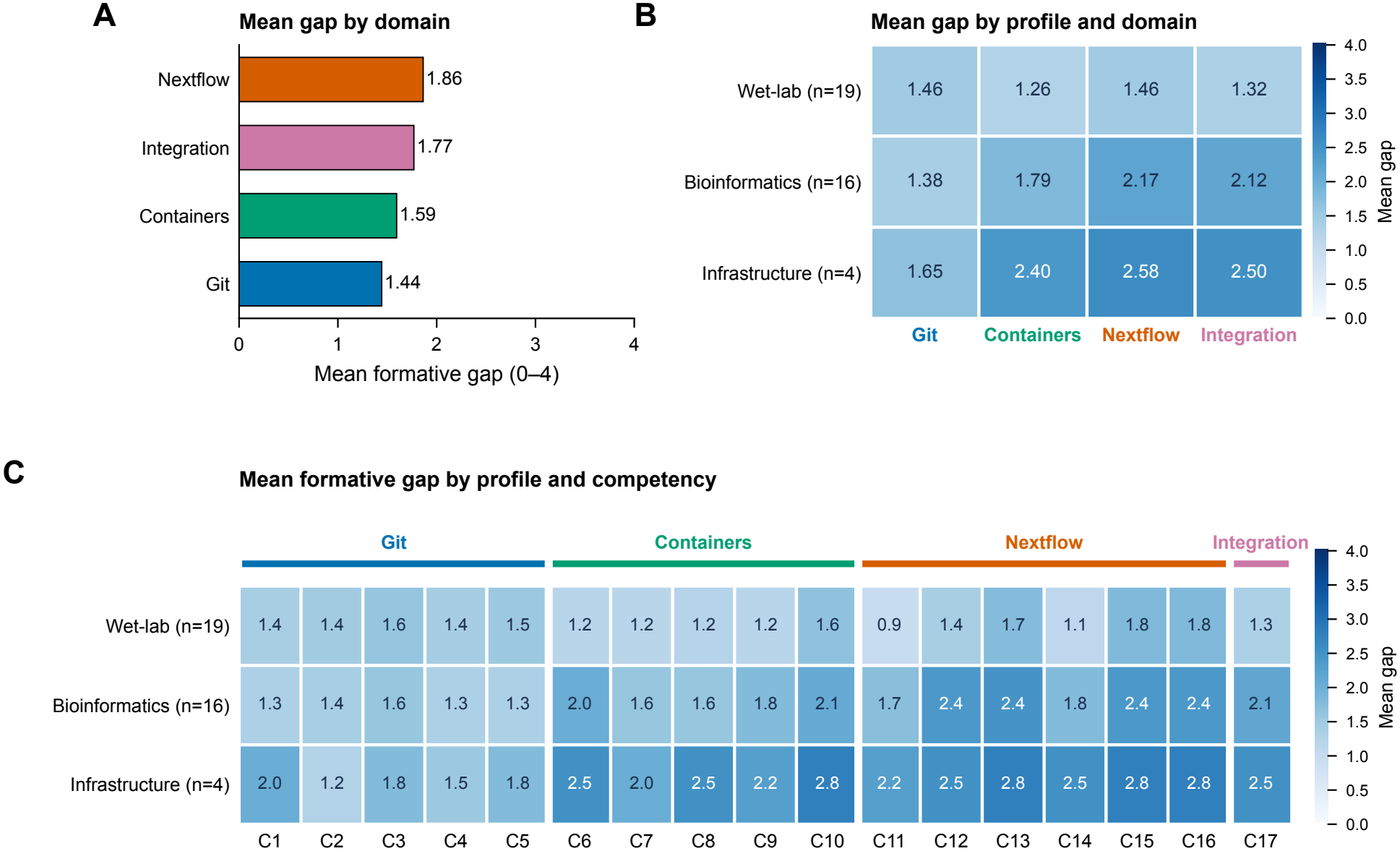
Formative gaps by domain, profile, and competency. Mean gaps (0–4) (A) by domain, (B) by profile and domain, and (C) by profile and competency. Because targets differ between profiles, contrasts reflect distance from each profile’s expectation.

### Baseline evidence shaped module design

Module topics were fixed by the course objectives, but the baseline results shaped the depth, emphasis, and support of each module. The instructors had initially planned to cover Git, containers, and Nextflow in greater depth; the baseline self-assessments revealed the limitations of the cohort, including low container and Nextflow scores among participants with computational backgrounds, and led them to design a more focused course and to include collaborative practical activities. Each module therefore comprised a lecture, an instructor-guided hands-on activity, and a mini-project on biological data carried out in teams of five, balanced by laboratory and learner profile so that participants with different backgrounds could support one another. Because Git proficiency was widely spread, the Git module combined version-control fundamentals with branching, merging, and collaboration. Low container scores called for introductory material: the module progressed from software environments to running, building, and debugging Singularity/Apptainer images [18], with step-by-step guides. The Nextflow module targeted the largest gaps (C13, C15, and C16) through a guided exercise with 16S rRNA amplicon data, covering configuration, Slurm job submission, and monitoring, followed by a mini-project on environmental samples. Materials are available at https://github.com/cnpem/TRAD2026 and in Zenodo [19, 20].

### Self-reported competency increased after training

Of the 39 baseline participants, 32 completed at least one post-training questionnaire (16 of 16 Bioinformatics, 13 of 19 Wet-lab, and 3 of 4 Infrastructure); matched data were available for 31 (Git), 29 (containers), and 24 (Nextflow) participants. Mean scores increased by 0.95 for Git (95% CI 0.72–1.20), 1.22 for containers (0.83–1.60), and 1.11 for Nextflow (0.70–1.53) (Fig 5A); most participants reported higher scores (27 of 31, 24 of 29, and 19 of 24), and all Wilcoxon tests were significant (Holm-adjusted *p <* 0.001), and results were similar among the 21 participants who completed all three questionnaires.

**Fig 5.**
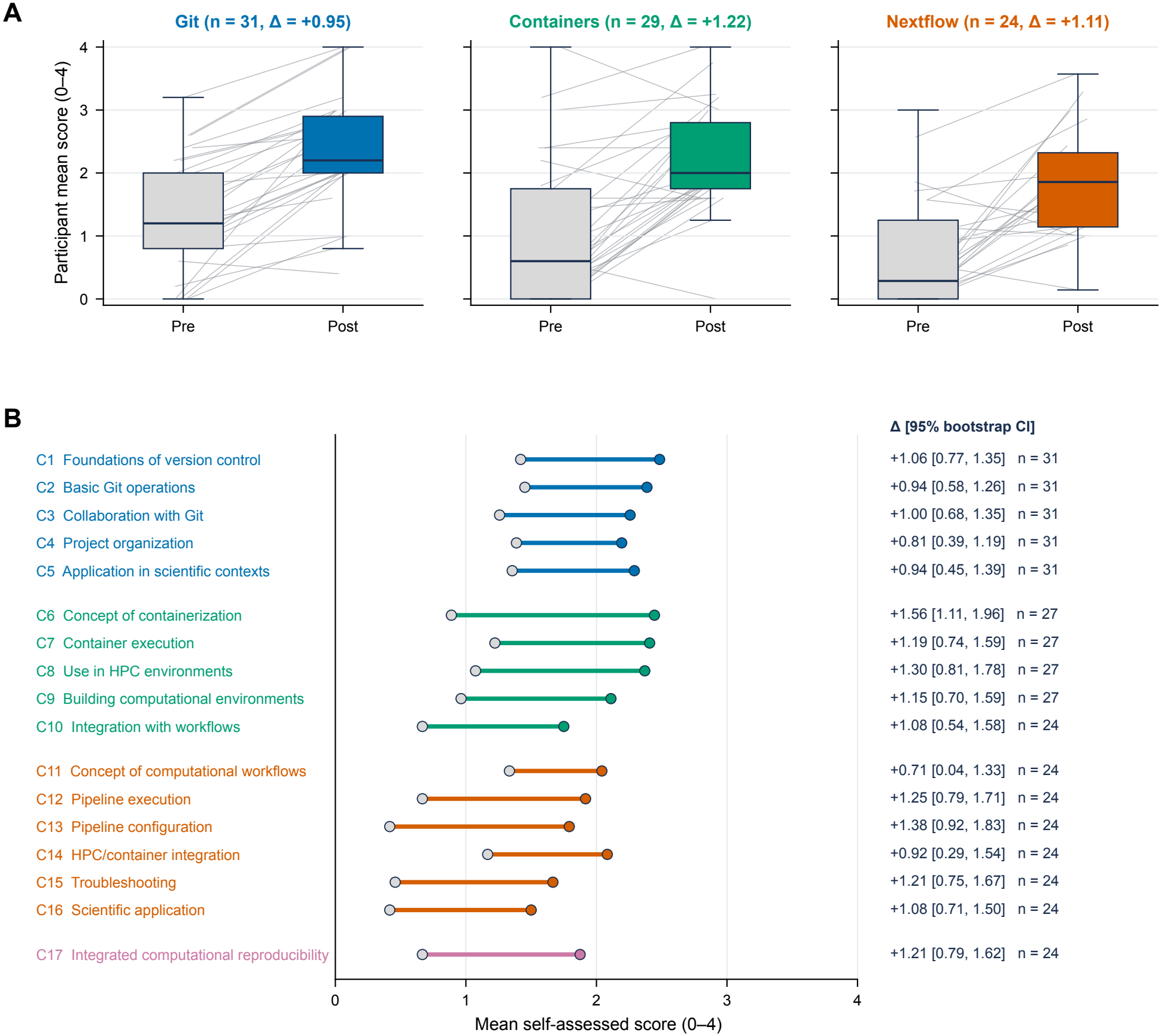
Self-reported competency before and after TRAD2026. (A) Participant mean scores before and after each module (Git, n = 31; containers, n = 29; Nextflow, n = 24). (B) Mean pre- and post-training scores per competency, with mean change (Δ), 95% bootstrap confidence interval, and n. All values are self-reported.

Mean change was positive for all 17 competencies (Fig 5B), largest for the concept of containerization (C6, +1.56) and pipeline configuration (C13, +1.38) and smallest for competencies with higher baseline scores (C11, +0.71; C4, +0.81). Nevertheless, four of the six Nextflow competencies (C12, C13, C15, C16) remained below 2 (“execution with guidance”) after training.

### Evaluation informed a proposal for the next edition

Eighteen participants completed the course evaluation. All rated the course 4 or 5 of 5 (mean 4.67), and materials and instructor support were rated favourably (Fig 6A and 6B). Fewer agreed that the time was sufficient for the content (11 of 18) or that the pace supported the activities (9 of 18); five rated the time for questions as fair or unsatisfactory, and the Nextflow module had the fewest favourable ratings (12 of 18). Open-ended suggestions (n = 16) most often concerned foundational preparation (10) and more time or adjusted pacing (7) (Fig S1 in S1 Text). These ratings alone would have suggested a uniformly successful course: satisfaction questionnaires capture how participants judged the training, not how their perceived proficiency changed in specific competencies. The CEREBRO self-assessments added this competency-level view, showing that four of the six Nextflow competencies remained below “execution with guidance” after training despite favourable overall ratings. Together with these results and the instructors’ observation of heterogeneous expertise within modules, the evaluation led to a proposal for the next edition, not yet fully defined: a one-week course with modules of at most 4 h, stratified by expertise, new introductory and advanced modules, and support sessions for environment setup and questions. Its implementation and effects remain to be evaluated.

**Fig 6.**
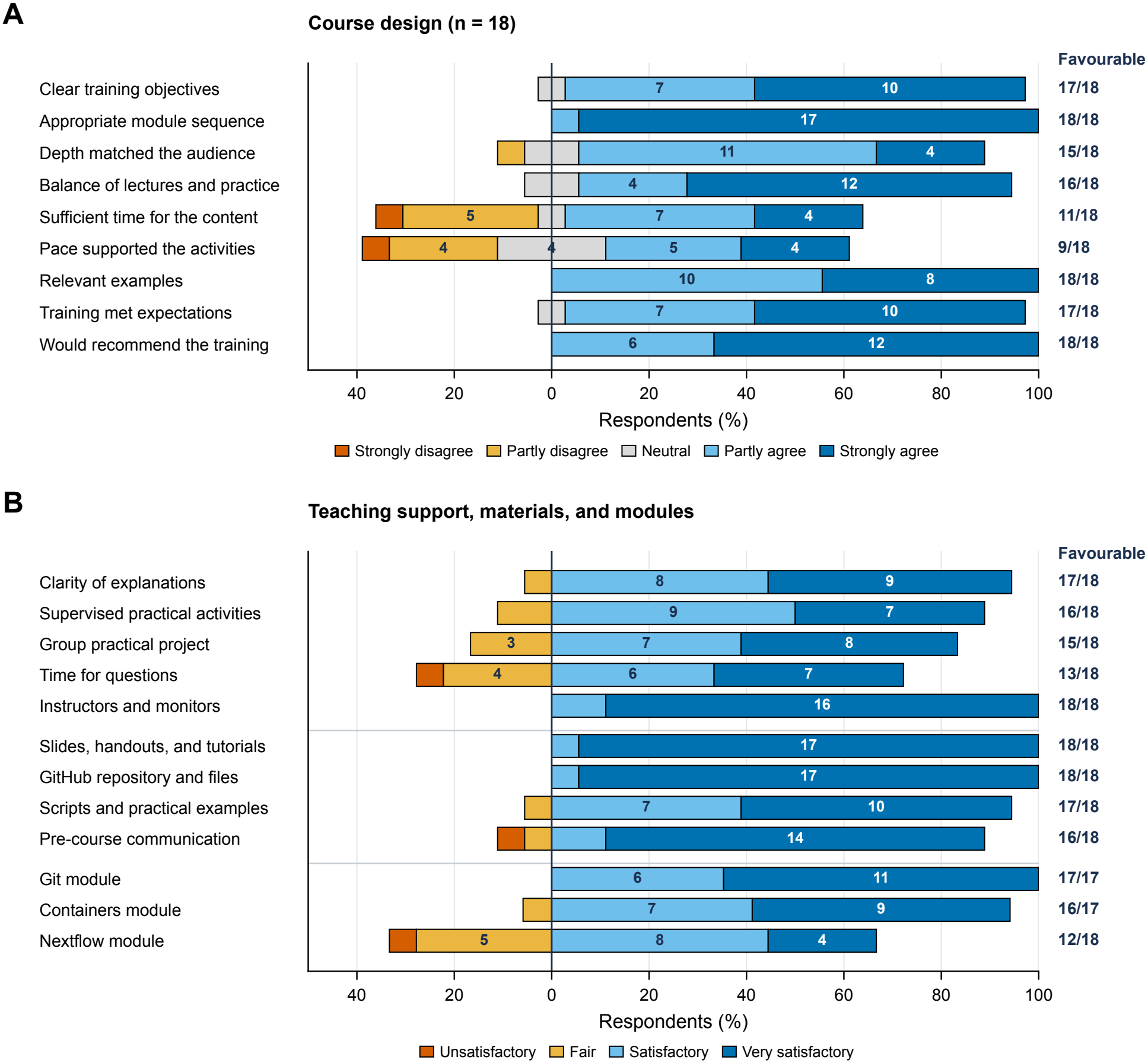
Participant evaluation of TRAD2026. (A) Course design and (B) teaching support, materials, and modules (n = 18; percent of valid responses; numbers are counts; right column, favourable responses).

## Discussion

### Evidence informs, but does not replace, instructor judgment

CEREBRO contributes not a new competency standard but a documented demonstration of how existing approaches can connect needs assessment, course design, and evaluation [4, 5]. Needs assessments show where learners need support, not how to teach them: instructors weighed the baseline results against the objectives, participants’ backgrounds, and available time. The evidence also revealed needs that job titles would not predict: Bioinformatics participants rated themselves low in Nextflow and integrated computational reproducibility, despite their computational background. Profile-specific targets helped interpret these results but reflect instructors’ expectations, not validated standards. Competency-level self-assessment also complements satisfaction surveys, which may rate a course highly even when specific competencies remain weak.

### Making training reproducible and sustainable

Teaching reproducible research is not the same as making training reproducible. FAIR training materials facilitate reuse [10, 11] but do not explain why a course was designed as it was. By documenting the links between objectives, assessments, activities, and evaluation, CEREBRO lets other instructors examine and adapt these decisions, in line with recommendations that competency frameworks be documented and maintained by their communities [12]. Sustainability also depends on local expertise and on moving from using resources to leading them [13]; we are exploring a community-driven extension of CEREBRO through the Open Life Science Seeds to Systems program.

### Limitations

Self-reported gains are not evidence of skill acquisition: self-assessment is subject to response shift and social desirability, and without performance-based assessment or a comparison group, causal effects cannot be inferred. This was a single-site study with a small cohort and unbalanced profiles (four Infrastructure participants), and follow-up was incomplete and uneven (32 of 39 participants; 16 of 16 Bioinformatics but 13 of 19 Wet-lab), so the post-training sample may over-represent engaged learners. Larger gains for competencies with low baseline scores may partly reflect regression to the mean and floor effects. The instrument has not been psychometrically validated, ordinal scores were averaged for description, only 18 participants completed the course evaluation, instructional decisions were not systematically recorded beyond the competency–instructional matrix (Table S1 in S1 Text), and long-term retention was not assessed. The feedback pathway will be tested only when the proposed changes are implemented. Future work should combine self-assessment with practical tasks and test CEREBRO in other institutions.

## Conclusion

CEREBRO shows that a structured competency assessment can inform both the design and the evaluation of bioinformatics training, linking learner needs, instructional decisions, and observed outcomes without establishing effects on practical skills. Open methods, data, and materials allow others to adapt it.

## Materials and methods

### Ethics statement

Data were collected and processed in accordance with the Brazilian General Data Protection Law (LGPD, Law No. 13,709/2018). Before responding, participants were informed about the survey’s purpose, the educational use of their answers, the data protection measures, and the possibility of aggregate reporting. Personal identifiers were used exclusively for deduplication, communication, and individual feedback, and were separated from the analytical dataset; pre- and post-training records were linked through pseudonymized identifiers. Given that the activity posed minimal risk and only aggregated, de-identified results are reported, written informed consent was waived.

### Study design and participants

This study combined the development of CEREBRO with its prospective implementation and observational evaluation in one cohort. TRAD2026 was organized by the Brazilian Biosciences National Laboratory (LNBio) and the Brazilian Biorenewables National Laboratory (LNBR) at the Brazilian Center for Research in Energy and Materials (CNPEM), Campinas, Brazil, and its three modules were delivered in person on September 4, 11, and 18, 2026.

Participants were recruited from the institutional research community. The baseline survey collected professional background, data-analysis and high-performance computing (HPC) experience, perceived needs, and self-assessed proficiency; participants were assigned to one of three learner profiles (Wet-lab, Bioinformatics, and Infrastructure) from their self-reported activities using predefined rules (S1 Text).

### Competency self-assessment

Each competency was self-assessed on a five-point ordinal scale (Table 3), giving the score *S*_*ic*_ ∈ {0, 1, 2, 3, 4} of participant *i* for competency *c*. Scores were interpreted as ordered categories of perceived proficiency, not performance; means were used for description.

**Table 3.**
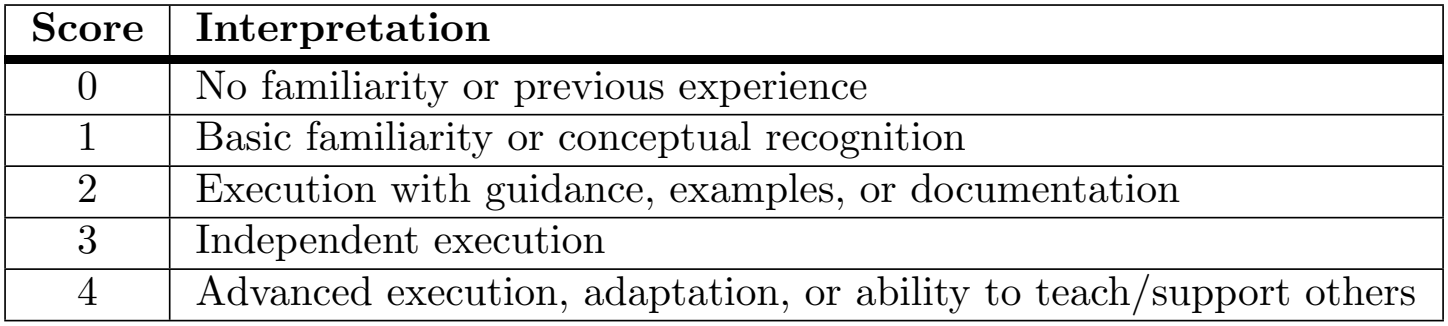
Self-assessment scale.

| **Score** | **Interpretation** |
|---|---|
| 0 | No familiarity or previous experience |
| 1 | Basic familiarity or conceptual recognition |
| 2 | Execution with guidance, examples, or documentation |
| 3 | Independent execution |
| 4 | Advanced execution, adaptation, or ability to teach/support others |

### Outcome assessment and analysis

At the end of each module, participants self-assessed its competencies with the same wording and scale; C10 (containers) was collected after the Nextflow module, together with C11–C17. Module-level summaries follow the domains: Git (C1–C5), containers (C6–C10), and Nextflow (C11–C16 plus integration, C17, which was assessed at the end of the course). For each participant *i* and competency *c* with both scores, the paired change was

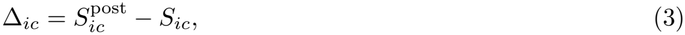

where 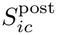 is the post-training score. Module-level changes averaged Δ_*ic*_ over the set *C*_*im*_ of matched competencies of module *m* and then over the *n*_*m*_ participants with matched data:

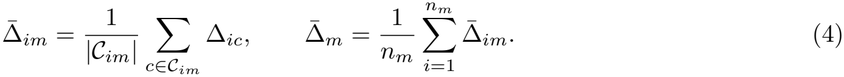

Mean changes were reported with 95% percentile bootstrap confidence intervals (5,000 participant-level resamples; competency-level intervals are unadjusted and descriptive), and module-level changes were tested with two-sided Wilcoxon signed-rank tests on 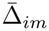 with Holm correction; all tests were exploratory. In an end-of-course questionnaire, participants rated format, support, resources, and modules. Statistics and figures were computed in Python with pandas, SciPy, and Matplotlib [21–23]; details are given in S1 Text.

## Data and code availability

De-identified data, results, and the code that reproduces all statistics and figures are available in Zenodo [24]. Identifiable survey exports are not shared, in accordance with the LGPD. Course materials and datasets are archived in Zenodo [19, 20].

## Supporting information

### S1 Text. Supporting information.

Extended methods (learner-profile assignment, instructional planning, data processing, descriptive statistics, paired and sensitivity analyses, computational implementation, and the feedback pathway in TRAD2026); Fig S1, suggestions for future editions (themes in the open-ended answers on improvements for future editions, n = 16; exploratory descriptive coding by one reviewer, with non-exclusive themes); and Table S1, competency–instructional matrix for TRAD2026 (for each competency, C1–C17: description, learning outcome, instructional objective, intended learning outcomes, learning experiences, training materials, planned delivery time, and instructional rationale).

## Use of artificial intelligence tools

During the preparation of this work, the authors used Microsoft 365 Copilot, based on GPT-5, and Claude (Claude Opus 5.5; Anthropic) to assist with programming, code review, testing, validation scripts, packaging, documentation, repository organization, manuscript structuring, language refinement, and figure planning. After using these tools, the authors reviewed and edited the content as needed and take full responsibility for the content of the published article.

## Acknowledgments

We thank the TRAD2026 participants for their time, engagement, and feedback, and José G. C. Pereira and Rick H. Hokama for technical support during the training and for valuable discussions. This work used the facilities and the Marvin high-performance computing cluster of the Brazilian Biosciences National Laboratory (LNBio), part of the Brazilian Center for Research in Energy and Materials (CNPEM), a private non-profit organization under the supervision of the Brazilian Ministry of Science, Technology, and Innovation (MCTI).

## References

1. Welch LR, Schwartz R, Lewitter F. A report of the curriculum task force of the ISCB Education Committee. PLoS Comput Biol. 2012;8(6):e1002570. doi:10.1371/journal.pcbi.1002570.

2. Welch L, Lewitter F, Schwartz R, Brooksbank C, Radivojac P, Gaeta B, et al. Bioinformatics curriculum guidelines: toward a definition of core competencies. PLoS Comput Biol. 2014;10(3):e1003496. doi:10.1371/journal.pcbi.1003496.

3. Welch L, Brooksbank C, Schwartz R, Morgan SL, Gaeta B, Kilpatrick AM, et al. Applying, evaluating and refining bioinformatics core competencies (an update from the Curriculum Task Force of ISCB’s Education Committee). PLoS Comput Biol. 2016;12(5):e1004943. doi:10.1371/journal.pcbi.1004943.

4. Mulder N, Schwartz R, Brazas MD, Brooksbank C, Gaeta B, Morgan SL, et al. The development and application of bioinformatics core competencies to improve bioinformatics training and education. PLoS Comput Biol. 2018;14(2):e1005772. doi:10.1371/journal.pcbi.1005772.

5. Brooksbank C, Brazas MD, Mulder N, Schwartz R, Ras V, Morgan SL, et al. The ISCB competency framework v. 3: a revised and extended standard for bioinformatics education and training. Bioinform Adv. 2024;4(1):vbae166. doi:10.1093/bioadv/vbae166.

6. Lloret-Llinares M, Carvajal-López P, Downing T, Gogol M, Ho Sui S, Nonell L, et al. Competencies for bioinformatics core facility scientists: extension of the ISCB competency framework for bioinformatics. Bioinform Adv. 2025;5(1):vbaf206. doi:10.1093/bioadv/vbaf206.

7. van Geest G, Di Cola V, Zahn-Zabal M, Marek D, Rossier G, Duchemin W, et al. Characterization of heterogeneous bioinformatics training needs in the AI era. bioRxiv [Preprint]. 2026. doi:10.64898/2026.10.22.761024.

8. Wilson G. Software Carpentry: lessons learned. F1000Res. 2014;3:62. doi:10.12688/f1000research.3-62.v2.

9. Teal TK, Cranston KA, Lapp H, White E, Wilson G, Ram K, et al. Data Carpentry: workshops to increase data literacy for researchers. Int J Digit Curation. 2015;10(1):135–43. doi:10.2218/ijdc.v10i1.351.

10. Hiltemann S, Rasche H, Gladman S, Hotz HR, Larivière D, Blankenberg D, et al. Galaxy Training: a powerful framework for teaching! PLoS Comput Biol. 2023;19(1):e1010752. doi:10.1371/journal.pcbi.1010752.

11. Garcia L, Batut B, Burke ML, Kuzak M, Psomopoulos F, Arcila R, et al. Ten simple rules for making training materials FAIR. PLoS Comput Biol. 2020;16(5):e1007854. doi:10.1371/journal.pcbi.1007854.

12. Bianco D, Sokolova D, Forshaw M, Ramírez-Marengo C, Karoune E, Gurwitz KT, et al. Ten simple rules for creating and maintaining FAIR competency frameworks. PLoS Comput Biol. 2026;22(11):e1014922. doi:10.1371/journal.pcbi.1014922.

13. Hu CP, Xu Z, Lazić A, Bhattacharya P, Seda L, Hossain S, et al. Open science in the developing world: a collection of practical guides for researchers in developing countries. Adv Methods Pract Psychol Sci. 2025;8(3):25152459251357565. doi:10.1177/25152459251357565.

14. Işık EB, Brazas MD, Schwartz R, Gaeta B, Palagi PM, van Gelder CWG, et al. Grand challenges in bioinformatics education and training. Nat Biotechnol. 2023;41:1171–4. doi:10.1038/s41587-023-01891-9.

15. Gurwitz KT, Gaur PS, Bellis LJ, Larcombe L, Alloza E, Balint BL, et al. A framework to assess the quality and impact of bioinformatics training across ELIXIR. PLoS Comput Biol. 2020;16(7):e1007976. doi:10.1371/journal.pcbi.1007976.

16. Di Tommaso P, Chatzou M, Floden EW, Barja PP, Palumbo E, Notredame C. Nextflow enables reproducible computational workflows. Nat Biotechnol. 2017;35(4):316–9. doi:10.1038/nbt.3820.

17. Cokelaer T, Cohen-Boulakia S, Lemoine F. Reprohackathons: promoting reproducibility in bioinformatics through training. Bioinformatics. 2023;39(Suppl 1):i11–20. doi:10.1093/bioinformatics/btad227.

18. Kurtzer GM, Sochat V, Bauer MW. Singularity: scientific containers for mobility of compute. PLoS One. 2017;12(5):e0177459. doi:10.1371/journal.pone.0177459.

19. Coimbra NAR, Martins-Junior J, Silva MKP, Guerra JVS. cnpem/TRAD2026: Treinamento em Reprodutibilidade para Análise de Dados (TRAD2026): Git, Containers e Nextflow (v20260917). Zenodo; 2026. doi:10.5281/zenodo.22819311.

20. Coimbra NAR, Silva MKP, Martins-Junior J, Guerra JVS. Conjuntos de dados para o Treinamento em Reprodutibilidade para Análise de Dados (TRAD2026). Zenodo; 2026. doi:10.5281/zenodo.22071921.

21. McKinney W. Data structures for statistical computing in Python. In: Proceedings of the 9th Python in Science Conference; 2010. p. 56–61. doi:10.25080/Majora-92bf1922-00a.

22. Virtanen P, Gommers R, Oliphant TE, Haberland M, Reddy T, Cournapeau D, et al. SciPy 1.0: fundamental algorithms for scientific computing in Python. Nat Methods. 2020;17:261–72. doi:10.1038/s41592-019-0686-2.

23. Hunter JD. Matplotlib: a 2D graphics environment. Comput Sci Eng. 2007;9(3):90–5. doi:10.1109/MCSE.2007.55.

24. Coimbra NAR, Silva MKP, Martins-Junior J, Guerra JVS. CEREBRO: de-identified data and analysis code for the competency-based evaluation of TRAD2026 reproducibility training. Zenodo; 2026. doi:10.5281/zenodo.25303557.

