## Supporting Information 1 for "CEREBRO: A competency-based framework for designing and evaluating reproducibility training in bioinformatics"

### S1 Text. Supporting information

### Extended methods

#### Learner-profile assignment

The baseline survey collected professional background, data-analysis and HPC experience, computational practices, perceived needs, and self-assessed proficiency in each competency. It also included conceptual knowledge questions on computational reproducibility, which instructors used as context but which were not part of the competency score or the outcome. Because the knowledge questions were not repeated after training, knowledge gain was not estimated.

Participants were assigned to one of three learner profiles (Wet-lab, Bioinformatics, and Infrastructure) on the basis of their self-reported main area of activity. When multiple categories applied, infrastructure (HPC) responsibilities took precedence, followed by bioinformatics and then experimental activities.

#### From diagnosis to instructional planning

Before the course, the instructors reviewed the CEREBRO assessments: profile composition, baseline competency distributions, targets and gaps, domain priorities, individual gap profiles, and knowledge-question responses. Baseline distributions were the main evidence; the remaining outputs added context. Rather than using the diagnostic questionnaire exclusively to describe the cohort, the instructional team used its outputs to identify bottlenecks, set priorities, and determine the appropriate conceptual and practical depth of each module. The module topics were fixed in advance by the course objectives and were not chosen on the basis of the diagnosis. Each module comprised a lecture on the topic, an instructor-guided hands-on activity, and a practical mini-project in groups of five participants, formed to balance laboratories and learner profiles. Activities used biological data from genomics, transcriptomics, shotgun metagenomics, and 16S rRNA amplicon sequencing. All materials (instructions, slides, scripts, questionnaires, and dataset descriptions) are available at `https://github.com/cnpem/TRAD2026` (v20260917) and archived in Zenodo [2].

#### Data processing

Baseline and post-training questionnaires were linked by e-mail address in a restricted processing step; identifiers, timestamps, and free-text answers were then removed, and each participant received a sequential code. Only participants with a baseline response were included in the paired analysis. The de-identified tables, and the scripts that derive every reported statistic and figure from them, are available with the manuscript.

#### Descriptive statistics and visualization

Statistics and figures were computed in Python (pandas, SciPy, Matplotlib). Baseline characteristics were summarized as counts and percentages, and scores and gaps as frequencies, means, medians, and standard deviations over valid observations. Domain scores and targets were averaged in the same way as domain gaps, and global indicators gave each of the four domains equal weight. Heatmaps display mean scores and gaps by competency and profile.

#### Paired analysis and sensitivity analysis

For module-level summaries, each participant's matched items were averaged within each module (Git, C1–C5; containers, C6–C10; Nextflow, C11–C17), so that each participant contributed one paired change per module. C10 was collected in the Nextflow questionnaire but, as a container competency, is summarised with the containers module. Mean paired changes were computed from participant-level differences, with 95% confidence intervals from percentile bootstrap (5,000 participant-level resamples; NumPy random generator, seed 20261117). Module-level changes were tested with two-sided Wilcoxon signed-rank tests on participant means, with Holm correction across the three modules. A sensitivity analysis was restricted to participants who completed all three post-training questionnaires. All tests were exploratory.

#### CEREBRO workflow used during the course

The CEREBRO workflow used to prepare the instructors’ diagnostic reports before the course was implemented in R [1] and covers survey import, column mapping, text normalization, deduplication, profile assignment, scoring, gap calculation, knowledge scoring, and generation of summaries and figures. The paired pre/post analysis is a separate component. Audit tables document column mapping, deduplication, and profile assignment.

#### Feedback pathway in TRAD2026

The framework includes a feedback pathway through which evaluation results inform the next edition of the training. In TRAD2026, post-training results (competency self-assessments and the results of participants’ practical activities) and feedback (participants’ comments and satisfaction forms) were collected and interpreted by the instructional team, and the resulting improvements were proposed for the next edition of TRAD. Because these changes have not yet been implemented, the iterative cycle across cohorts could not be evaluated in this proof-of-concept study.

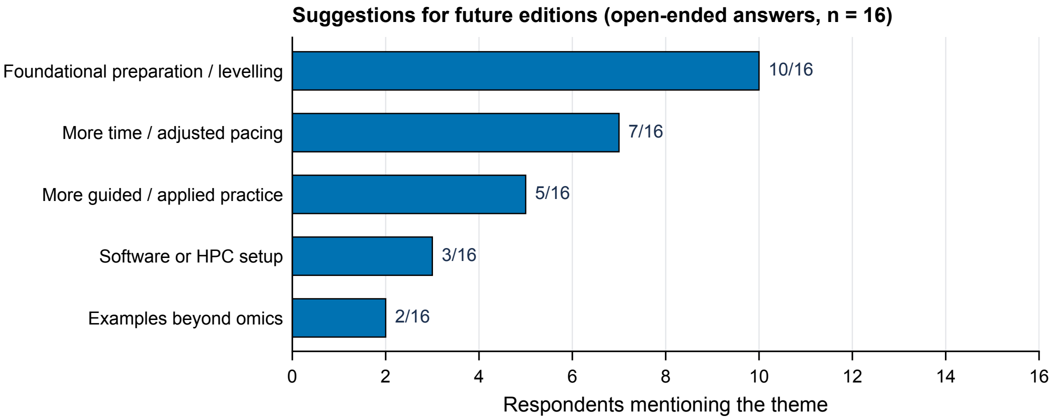

**Fig S1. Suggestions for future editions.** Themes in the open-ended answers to the question on improvements for future editions (n = 16); exploratory descriptive coding by one reviewer, with non-exclusive themes.

**Table S1. Competency–instructional matrix for TRAD2026.** For each competency (C1–C17): description, learning outcome, instructional objective, intended learning outcomes, learning experiences, training materials, planned delivery time, and instructional rationale.

| ID | Competency and description | Learning outcome and objective | Intended learning outcomes | Learning experiences (trainees) | Training materials | Time | Instructional rationale |
| --- | --- | --- | --- | --- | --- | --- | --- |
| **Git** | | | | | | | |
| **C1** | **Foundations of version control**<br>Understanding commits, branches, and merges | GIT-LO1<br>Conceptual understanding | • Explain the principles of version control<br>• Distinguish repositories, commits, branches, and merges<br>• Describe the role of Git in scientific reproducibility | • Follow a guided demonstration of the complete version-control workflow<br>• Explore visual examples of commit histories<br>• Answer brief questions during the session | • Conceptual slides<br>• Example repository with commit history<br>• Git workflow diagram | 30 min | Introduces fundamental concepts, emphasizing mental-model development and lowering the initial learning barrier |
| **C2** | **Basic Git operations**<br>Using clone, commit, and branch operations | GIT-LO2<br>Basic technical operations | • Initialize and clone repositories<br>• Create commits and inspect change histories<br>• Create and manage branches | Individual hands-on activity: clone a repository, edit files, commit changes, create branches, and navigate between versions | • Course repository template<br>• Step-by-step tutorial<br>• Git command cheat sheet | 45–60 min | Consolidates essential operations through guided practice and real-time feedback |
| **C3** | **Collaboration with Git**<br>Using pull requests and peer review | GIT-LO3<br>Collaboration | • Work in shared repositories<br>• Create and review pull requests<br>• Resolve merge conflicts | Group work (4–5 learners): use individual branches, submit pull requests, review peers’ code, and resolve merge conflicts | • Shared group repository<br>• Collaboration guide (GitHub/GitLab)<br>• Simulated merge-conflict exercise | 60–75 min | Simulates an authentic collaborative workflow, emphasizing communication, integration, and conflict resolution |
| **C4** | **Project organization**<br>Project structure and good practices | GIT-LO4<br>Project organization and good practices | • Organize projects in a reproducible way<br>• Document changes and versions<br>• Apply version-control good practices | Reorganize a poorly structured repository by improving its directory structure, commit messages, and README file | • Poorly organized example repository (case study)<br>• Good-practice checklist<br>• README template | 30–45 min | Emphasizes project quality and organization, linking version control with scientific reproducibility |
| **C5** | **Application in scientific contexts**<br>Applying Git to data analysis | GIT-LO5<br>Transfer to scientific contexts | • Apply Git to real-world data-analysis projects<br>• Use version control to ensure analysis traceability | Mini-project: apply Git to a realistic scenario (e.g., an analysis script), version changes, and document the project’s evolution | • Small dataset and example script<br>• Scientific project template<br>• Traceability guide | 45–60 min | Integrates acquired competencies in an applied setting and prepares learners for real research projects |
| **Containers** | | | | | | | |
| **C6** | **Concept of containerization**<br>Differences between virtual machines and containers | CTN-LO1<br>Conceptual understanding | • Explain the concept of containerization<br>• Distinguish containers from virtual machines<br>• Describe the role of containers in computational reproducibility | • Follow a guided explanation with visual examples<br>• Compare local and containerized execution<br>• Discuss reproducibility challenges interactively | • Conceptual slides<br>• Comparative diagrams (VM vs. container)<br>• Real-world examples of inconsistent computing environments | 30 min | Introduces the core concepts and emphasizes the importance of containers for reproducibility |
| **C7** | **Container execution**<br>Running Docker/Singularity containers | CTN-LO2<br>Container execution | • Run Docker and Singularity containers<br>• Understand container images and running containers<br>• Run simple applications in an isolated environment | Hands-on: launch a preconfigured container, run commands inside it, and compare outputs with the local environment | • Prebuilt Docker/Singularity images<br>• Basic commands guide<br>• Controlled test environment | 45–60 min | Introduces container execution through direct hands-on experience |
| **C8** | **Use in HPC environments**<br>Running containers on a computing cluster | CTN-LO3<br>Use in HPC environments | • Run containers on HPC systems using Singularity/Apptainer<br>• Understand limitations and differences compared with Docker<br>• Use container images on a cluster | Run containers in an HPC environment, test them with real data, and observe differences between local and cluster execution | • HPC access (or a simulated environment)<br>• Prepared Singularity image<br>• Example execution script | 45–60 min | Applies containerization to research computing and connects the training to an institutional HPC context |

*Table S1 (continued)*

| ID | Competency and description | Learning outcome and objective | Intended learning outcomes | Learning experiences (trainees) | Training materials | Time | Instructional rationale |
| --- | --- | --- | --- | --- | --- | --- | --- |
| **C9** | **Building computational environments**<br>Understanding Dockerfiles and container recipes | CTN-LO4<br>Building reproducible environments | • Understand how to build container images<br>• Interpret a Dockerfile or Singularity recipe<br>• Modify an execution environment | Inspect a Dockerfile or container recipe, change simple parameters, and rebuild or adapt the environment | • Example Dockerfile<br>• Singularity recipe<br>• Reproducible-environment template | 45 min | Develops a structural understanding of how computing environments are defined and controlled |
| **C10** | **Integration with workflows**<br>Using containers in analytical pipelines | CTN-LO5<br>Integration with scientific workflows | • Apply containers in analysis pipelines<br>• Understand the role of containers in workflows (Nextflow)<br>• Relate containerization to data reproducibility | Mini-exercise: run a simple containerized pipeline, observe isolation and consistency, and discuss integration with Nextflow | • Simple containerized pipeline<br>• Small dataset<br>• Execution script | 45–60 min | Connects containerization to scientific analysis and prepares learners for the Nextflow module |
| **Nextflow** | | | | | | | |
| **C11** | **Concept of computational workflows**<br>Understanding computational pipelines | NXT-LO1<br>Conceptual understanding of workflows | • Explain the concept of a computational workflow<br>• Distinguish manual from automated execution<br>• Describe the role of Nextflow in reproducibility | Follow a guided explanation, visualize pipeline execution, and discuss the limitations of manual scripts | • Conceptual slides<br>• Workflow diagrams<br>• Comparative example (script vs. pipeline) | 30 min | Introduces pipeline abstraction and the need for reproducible automation |
| **C12** | **Pipeline execution**<br>Using the nextflow run command | NXT-LO2<br>Pipeline execution | • Execute pipelines using Nextflow<br>• Use basic commands (nextflow run)<br>• Understand the execution structure | Hands-on: run a simple pipeline, adjust basic parameters, and observe step-by-step execution | • Example pipeline (nf-core or simplified)<br>• Small dataset<br>• Execution guide | 45–60 min | Introduces workflow execution through direct hands-on experience |
| **C13** | **Pipeline configuration**<br>Adjusting pipeline parameters | NXT-LO3<br>Configuration and parameterization | • Adjust execution parameters<br>• Modify inputs and profiles<br>• Understand configuration files | Change pipeline parameters, run with different inputs, and compare results | • Example configuration file<br>• Parameter templates<br>• Alternative dataset | 45 min | Builds learner autonomy in running and adapting pipelines |
| **C14** | **HPC/container integration**<br>Distributed execution of workflows | NXT-LO4<br>Integration with containers and HPC | • Run pipelines with containers<br>• Use execution profiles (local vs. HPC)<br>• Understand workflow portability | Hands-on: run a containerized pipeline, test local vs. HPC execution, and compare behavior | • Container-enabled pipeline<br>• Nextflow profiles (local/HPC)<br>• HPC environment or simulation | 60 min | Integrates concepts from previous modules by linking computing environments with workflow execution |
| **C15** | **Troubleshooting**<br>Reading and interpreting logs and errors | NXT-LO5<br>Interpretation and troubleshooting | • Interpret logs and outputs<br>• Identify common failures<br>• Correct simple errors | Analyze real execution logs, identify simulated errors, and correct pipeline execution | • Real execution logs<br>• Error examples<br>• Troubleshooting checklist | 45–60 min | Develops critical practical skills for diagnosing and resolving workflow problems |
| **C16** | **Scientific application**<br>Applying pipelines to real-world analyses | NXT-LO6<br>Transfer to scientific contexts | • Apply pipelines to real-world scenarios<br>• Understand end-to-end reproducibility<br>• Connect Git, containers, and Nextflow | Mini-project: run a complete pipeline, document its execution, and discuss process reproducibility | • Integrated pipeline<br>• Applied dataset<br>• Documentation template | 60 min | Consolidates learning across all modules in a realistic analytical workflow |
| **Integration** | | | | | | | |
| **C17** | **Integrated computational reproducibility**<br>Combined use of Git, containers, and Nextflow | INT-LO1<br>Integrated computational reproducibility | Integrate Git, containers, and Nextflow into an end-to-end scientific workflow. and document reproducible computational workflows. | Integrative mini-project: trainees execute a complete scientific workflow using Nextflow, manage and track changes through Git, and use containers to encapsulate software dependencies. | • Workflow scripts and configuration files<br>• reproducibility documentation. | 60 min | Promote cross-module knowledge integration and the transfer of acquired competencies to authentic scientific contexts. |

### References

1. R Core Team. R: a language and environment for statistical computing. Vienna, Austria: R Foundation for Statistical Computing; 2025. Available from: https://www.R-project.org/.

2. Coimbra NAR, Martins-Junior J, Silva MKP, Guerra JVS. cnpem/TRAD2026: Treinamento em Reprodutibilidade para Análise de Dados (TRAD2026): Git, Containers e Nextflow (v20260917). Zenodo; 2026. doi: 10.5281/zenodo.22819311.
