## Supplementary figures and images for "CEREBRO: A competency-based framework for designing and evaluating reproducibility training in bioinformatics"

### Fig S1

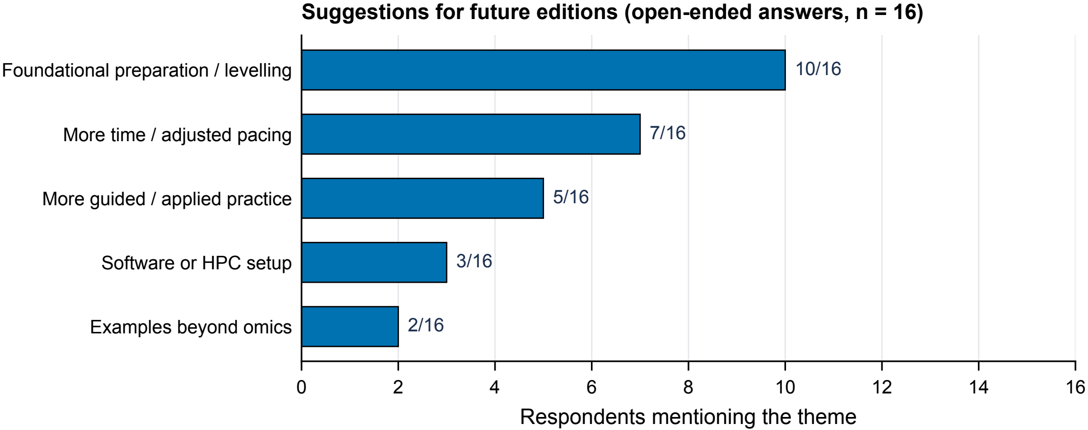

Suggestions for future editions (open-ended answers, n = 16)
Foundational preparation / levelling 10/16
More time / adjusted pacing 7/16
More guided / applied practice 5/16
Software or HPC setup 3/16
Examples beyond omics 2/16
0 2 4 6 8 10 12 14 16
Respondents mentioning the theme
